# Insulin recruits prefrontal processes implicated in dietary regulation

**DOI:** 10.64898/2026.12.07.771932

**Authors:** Caspar J. Geissler, Arasch Mostauli, Stefanie Brassen

**Author notes:** Equally contributing (Caspar J. Geissler, Arasch Mostauli).

## Abstract

Prefrontal regulation over food choice can be impaired in obesity and type 2 diabetes, conditions frequently associated with insulin resistance. Central insulin is known to attenuate food valuation in mesolimbic pathways, but whether it also engages prefrontal processes implicated in dietary regulation remains unclear. In a double-blind, placebo-controlled crossover study, we combined intranasal insulin with functional MRI and an incentivized food-wanting task that manipulated attention to taste or health attributes of food stimuli. Overnight-fasted lean participants (n = 40) expressed their wanting for individualized food items via grip force after judging the tastiness or healthiness of each item. Insulin diminished the impact of taste focus on effort-based wanting for palatable, unhealthy foods and increased superior frontal activity when tastiness was emphasized. This prefrontal cluster overlapped with a region engaged under placebo when the health focus reduced food wanting. Insulin further lowered accumbens activity, consistent with its known role in food valuation. By combining pharmacological and attentional manipulations, these findings suggest that central insulin acts not only on appetitive drive but also on prefrontal processes implicated in dietary regulation, which may be compromised in insulin-resistant states.

---

Obesity and type 2 diabetes are among the leading preventable causes of morbidity and mortality worldwide and are expected to remain so in the future [1,2]. In this context, hedonic eating -defined here as the overconsumption of highly palatable, energy-dense foods at the expense of healthier options -contributes substantially to excess weight gain and the development of metabolic disease [3,4]. While insulin’s peripheral role in glucose regulation is well established, converging evidence now highlights central insulin signaling within mesolimbic circuits as a key modulator of hedonic and motivational aspects of food intake [5–7].

In animal models, insulin action in the ventral tegmental area (VTA) suppresses dopamine release into the nucleus accumbens (NAc), thereby reducing the salience of palatable foods and hedonic feeding [8,9]. In translational human studies, intranasal insulin (INI) increases brain insulin availability, reduces food-value signals in the NAc, and diminishes the valuation of palatable foods [7,10]. Importantly, this modulation is altered in insulin-resistant individuals, implicating central insulin resistance in dysregulated hedonic eating [7,11].

In humans, however, eating decisions are also critically shaped by cognitive control mechanisms that balance immediate taste preferences against longer-term health goals [12–14]. Neural networks supporting self-control over food intake include prefrontal regions such as the inferior frontal and medial frontal gyri, which are thought to modulate hedonic signals in limbic and striatal areas [12,13,15]. These networks are preferentially engaged when directing attention towards healthiness as opposed to tastiness during food valuation [13] or when dieters successfully decided against unhealthy, palatable foods [12]. Researchers have interpreted this pattern, together with concurrent lateral prefrontal activation, as a marker of successful self-control [12–14]. Despite evidence for insulin receptors in the frontal cortex and links between central insulin signaling and cognitive flexibility [16–18], it remains unclear whether insulin also influences prefrontal processes implicated in dietary regulation. Our previous finding that mesolimbic insulin sensitivity predicts long-term dietary success [11] raises the possibility that insulin supports such regulation not only by attenuating appetitive signals, but also by promoting prefrontal engagement.

Building on our previous work identifying insulin’s effects on hedonic food valuation and activation in dopaminergic structures like the NAc [7,11], here we integrate metabolic and cognitive perspectives using an individualized food-wanting paradigm (modified from [13]), in combination with intranasal insulin administration (INI). In a placebo-controlled, double-blind, crossover pharmacological fMRI study, normal-weight, overnight-fasted young adults performed a food-wanting task in which attentional focus was manipulated to emphasize either short-term taste or long-term health attributes of food items. Wanting was quantified using grip-force effort, providing a motivational measure beyond subjective ratings. Individually selected palatable, unhealthy foods were chosen to facilitate the detection of both health-focus effects on wanting and potential regulatory effects of insulin during taste-focused wanting.

By manipulating both insulin administration and attentional focus within the same participants, this design allowed us to characterize prefrontal recruitment during health-focused wanting under placebo and determine whether insulin also engages this circuitry during taste-focused wanting. We hypothesized that (i) emphasizing healthiness would reduce wanting and recruit prefrontal control regions [13], whereas emphasizing tastiness would increase wanting and activate the NAc [7] for palatable, unhealthy foods; (ii) INI would reduce accumbal activity associated with wanting of palatable foods; and (iii) INI would enhance activation in the prefrontal cortex when tastiness was emphasized.

Our findings extend central insulin action beyond accumbal responses to prefrontal engagement during hedonic food wanting. By characterizing prefrontal recruitment accompanying reduced wanting under both a health focus and insulin within the same experimental framework, this study links metabolic signaling to neural processes implicated in dietary regulation and provides a basis for investigating their disruption in metabolic disorders.

## Results

### Task overview

Forty healthy, non-diabetic normal-weight participants (see Table 1) completed a double-blind crossover study with one screening visit followed by two pharmacological fMRI sessions (see Fig. 1). The fMRI sessions were spaced at least one week apart (range: 7–28 days, mean = 10.7, SD = 5.9) and conducted after a minimum 10-hour overnight fast. Participants received either 160 IU intranasal insulin (INI, [19]) or placebo, in counterbalanced order, before performing an individualized food wanting task designed to manipulate self-control by directing consideration to either the tastiness or the healthiness of food items (Fig.1; Methods). In each trial, participants first judged whether a food item was tasty (taste context, TC) or healthy (health context, HC); in a natural condition (NC), they provided a button press without a directed attribute focus. They then indicated their wanting by applying force to a calibrated handgrip device, with trial-wise grip force (normalized to each participant’s maximal voluntary contraction, expressed as % effort) serving as an objective measure of motivational effort. After scanning, for ecological validity, participants consumed two items randomly selected from those eliciting the highest grip force.

**Figure 1.**
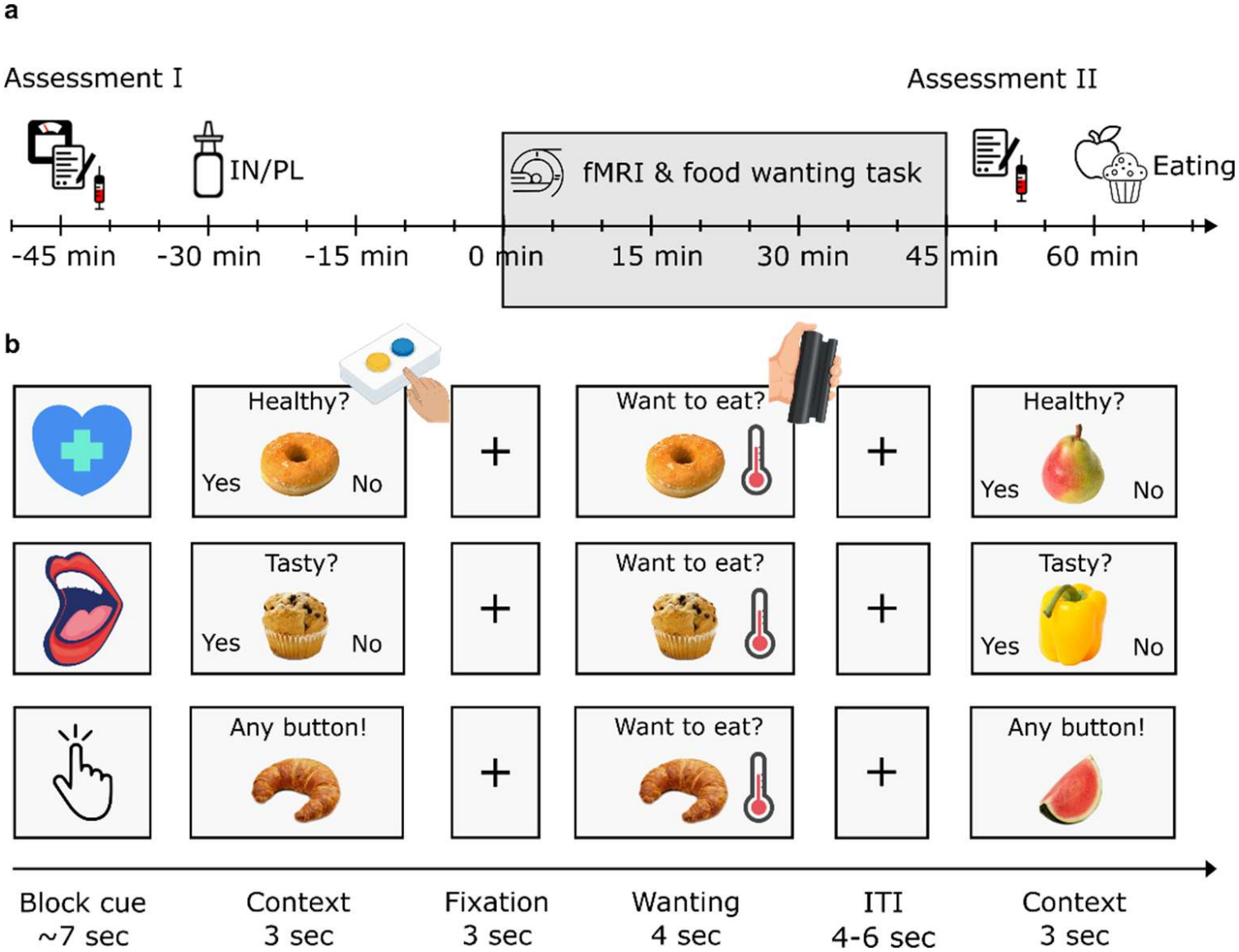
Outline of study design and experimental task. (a) Experimental protocol. Assessments (hunger, mood, blood samples) took place before (I) and after (II) the scan; insulin or placebo was administered intranasally before scanning, and participants finally consumed two highly wanted food items**. (b)** Schematic representation of the experimental paradigm. Block cues (in pseudorandomized order) announced the current context in which participants should consider a food item (10 items per block). In the health block (upper row), participants rated the healthiness of the food item before indicating their willingness to consume it by squeezing the handgrip device. In the taste block (middle row), they first rated the tastiness of each food item; in the natural block (lower row), they were free to press any of the two response buttons before indicating food wanting. Handgrip force was fed back visually by the scaled filling of a thermometer. The inter-trial interval (ITI) was randomly jittered by sampling a continuous uniform distribution between 4 and 6 s. *Note: Food pictures are similar (not identical) to experimental stimuli due to copyright; sourced from food.pics databank* [20].

**Table 1.** Sample characteristics.

|  |  |
|---|---|
| Sample size | 40 |
| Age (years) | 25.9 (0.5) |
| Sex (female/male) | 20/20 |
| BMI (kg/m<sup>2</sup>) | 22.0 (0.3) |
| Waist (cm) | 76.1 (1.2) |
| Body fat (%) | 22.0 (1.3) |
| HbA1C (%) | 5.1 (0.1) |
| HOMA-IR | 1.2 (0.1) |
| Glucose (mmol/l) | 4.7 (0.1) |
| Insulin (pmol/l) | 40.0 (2.6) |

BMI, body mass index, HOMA-IR, Homeostatic Model Assessment for Insulin Resistance. s.e.m. in parentheses. Metabolic parameters did not differ between the insulin and the placebo session (see Supplementary Table 2). BMI range: 18.5–25.8 kg/m<sup>2</sup>.

### Item selection

During the screening visit, participants rated 200 food items for palatability and healthiness. These ratings informed the iterative selection of 40 individualized items per participant, assigned to four categories: palatable-unhealthy (PU, n = 15), unpalatable-healthy (UH, n = 15), palatable-healthy (PH, n = 5), and unpalatable-unhealthy (UU, n = 5). With our focus on hedonic eating and self-control, we prioritized PU items, which represent high hedonic value and thus required self-control to inhibit intake. UH items served as a control condition with low hedonic appeal and minimal self-control demands to inhibit food intake. The remaining items were included to increase stimulus variability. Post-scanning validation confirmed that PU items were significantly tastier but less healthy than UH items (Supplementary Table 1).

### Behavioral context effects on food wanting

Placebo-session analyses first verified successful item selection: PU items were more frequently judged tasty than UH items in the scanner (94.9% vs. 46.2%; T_(39)_ = 10.4, *P* < 0.001, d = 1.6, t-test), while UH items were more often rated healthy than PU items (78.1% vs. 4.8%; T_(39)_ = 23.0, *P* < 0.001, d = 3.6, t-test; Fig. 2c). Participants responded faster to taste judgments for PU items (mean = 1102.7 ms, s.e.m. = 24.2 ms) than to health judgments (mean = 1211.4 ms, s.e.m. = 24.4 ms; T_(39)_ = 4.6, *P* < 0.001, d = 0.72, t-test), while no difference emerged for UH items (T_(39)_ = 1.1, *P* = .29, t-test; Fig. 2d). Confirming the intrinsic preference for hedonic foods, wanting was greater for PU than UH items in the natural condition (T_(39)_ = 11.5, *P* < 0.001, d = 1.82, t-test; Fig. 2a). We then tested the effect of condition (TC/HC) on the wanting of food items with high and low palatability (PU/UH) using a repeated-measures ANOVA (rmANOVA). Results revealed a significant condition-by-item interaction (F_(1,39)_ = 9.5, *P* = 0.004, η² = 0.20, rmANOVA). Holm-Bonferroni-corrected t-tests showed that effort-based wanting was significantly higher in TC than HC for PU items (T_(39)_ = 2.4, *P* = 0.022, d = 0.37, one-sided) but unchanged for UH items (T_(39)_ = -0.7, *P* = 0.46, two-sided). This demonstrates a selective context effect for PU items, with relatively reduced wanting when health aspects were emphasized and increased wanting when emphasizing taste aspects (Fig. 2b).

**Figure 2.**
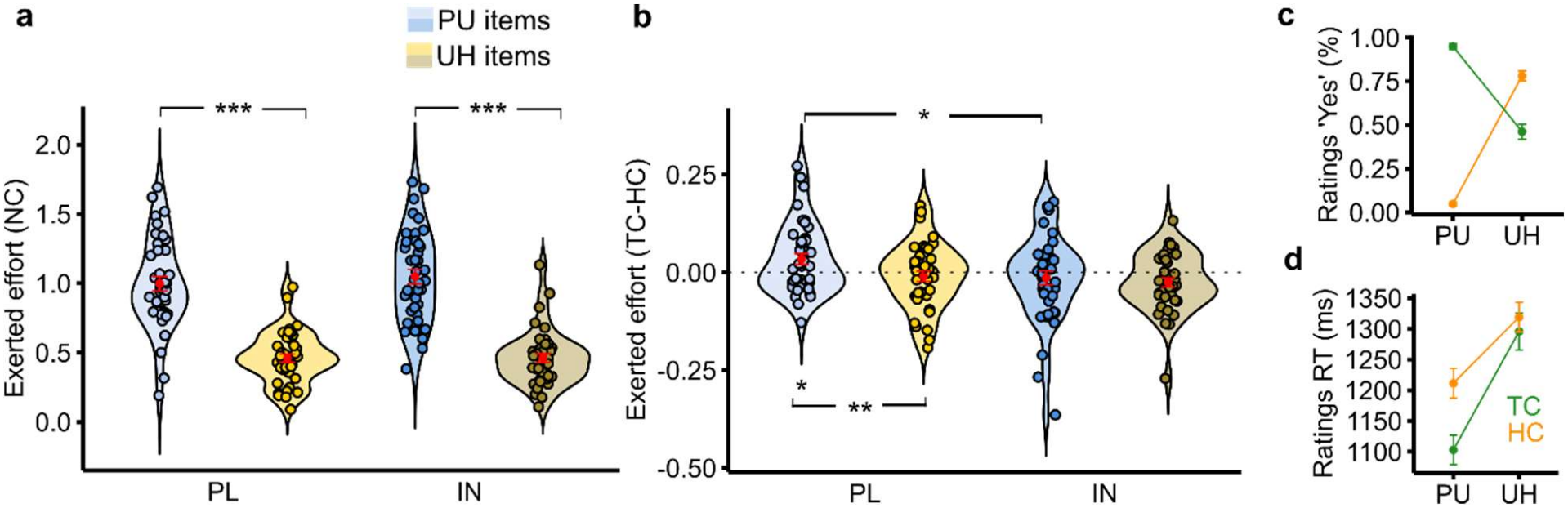
Behavioral condition, item and insulin effects. **(a)** Violin plots including mean and s.e.m. illustrating elevated wanting -as indicated by exerted grip force effort -for palatable unhealthy (PU) compared to unpalatable healthy (UH) food items in the natural condition (NC) under both placebo (PL) and the insulin (IN) sessions. **(b)** Violin plots including mean and s.e.m. illustrating elevated wanting for PU items in the taste (TC) compared to the health (HC) condition under placebo, which was absent for UH items; this TC-boosting effect for PU items was significantly attenuated under insulin. **(c, d)** Group means and s.e.m. of percentage yes ratings **(c)** and rating reaction times **(d)** for PU and UH items under TC and HC in the placebo session. PU items received higher and faster taste ratings in TC, and slower, fewer health ratings in HC. * *P* < 0.05, ** *P* < 0.01, *** *P* < 0.001

### Insulin modulation of food wanting

We first confirmed that hunger, mood, and metabolic parameters did not differ between placebo and insulin sessions (see Supplementary Table 2). To investigate insulin-mediated effects on effort-based PU wanting, we performed a rmANOVA on exerted effort with the factors condition (TC/HC/NC) and session (placebo/insulin). This analysis revealed a significant session-by-condition interaction (F_(1.99,77.65)_ = 3.2, *P* = 0.048, η² = 0.08, rmANOVA). Specifically, wanting for PU items during TC, relative to both NC and HC, was significantly reduced following insulin administration compared with placebo (TC > NC _PL>IN_: T_(39)_ = 2.3, *P* = 0.026, d = 0.36; TC> HC _PL>IN_: T_(39)_ = 2.1, *P* = 0.026, d = 0.34, one-sided t-tests, Holm-Bonferroni corrected; Fig. 2b). No significant insulin effect was observed for HC relative to NC (*P* > 0.9), nor for UH items across or between conditions when using the same rmANOVA structure (all *P* > 0.2; Fig. 2b). Wanting during NC alone did not differ between sessions for either PU or UH items (Fig. 2a). Exploratory analyses further showed no influence of participant sex (see Supplementary Information). Moreover, taste and health ratings remained stable across sessions (all *P* > 0.15, see Supplementary Table 1).

### Neural correlates of context-dependent food wanting

To examine how context manipulation and INI influenced the brain’s reward and cognitive control system, we analyzed blood oxygenation level-dependent (BOLD) activity measured during participants’ indicated food wanting (indexed by exerted grip force) using a two-level random effects model. At the first level, wanting-onset regressors for PU, UH and all other (“rest”) items were modeled separately for TC, HC and NC. At the second level, we implemented a two-factorial (placebo only) and a three-factorial design (placebo vs. insulin), each including the factors item (PU/UH) and condition (TC/HC/NC) to address our main research questions. Imaging results are reported when passing a family-wise error (FWE) correction at a whole-brain cluster-threshold (cluster forming threshold *P* < 0.001 uncorrected) or within bilateral masks of the NAc (see Methods).

Contrast analysis of PU versus UH items across conditions during the placebo session revealed stronger activation in a network of valuation- and attention-related regions, including the ventromedial prefrontal cortex, posterior cingulate cortex, and bilateral occipito-parietal cortices (see Supplementary Table 3). No significant clusters were found for the reverse contrast (UH >PU). Guided by behavioral findings, we next tested for neural differences during PU wanting when taste versus health aspects were emphasized. This analysis showed increased activation under the taste relative to health focus (TC > HC) in the left NAc (peak: -9, 16, -2, *P* = 0.048, FWE corrected; Figure 3), as well as in the superior temporal gyrus and supplementary motor cortex (Supplementary Table 3). Conversely, emphasizing health aspects during food wanting (HC >TC) elicited greater activation in the right Superior Frontal Gyrus (sFG) (peak: 22, 47, 36, *P* < 0.001 FWE cluster-corrected; Fig. 3). No significant condition-related activation differences were observed for UH items.

**Figure 3.**
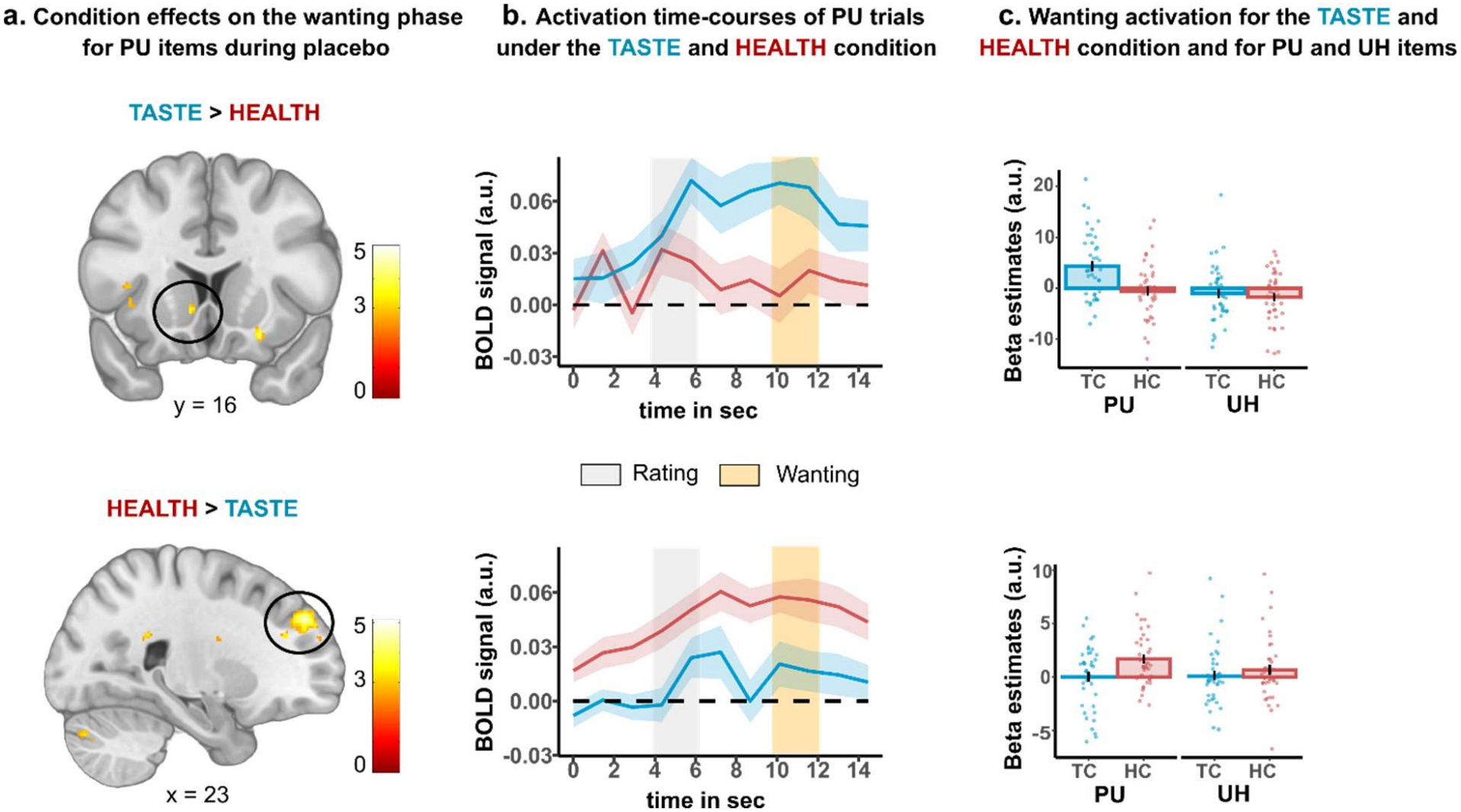
Condition effects on PU activation patterns during the placebo session. **(a)** Greater activity was observed in the left nucleus accumbens (NAc) for the taste compared to the health condition during the wanting phase of palatable unhealthy (PU) items. In contrast, the right superior frontal gyrus (sFG) showed stronger engagement for PU wanting in the health (HC) compared to the taste condition (TC). All peaks are significant at *P* < 0.05 FWE corrected (NAc: small-volume corrected; sFG: whole-brain cluster-level). Activations are overlaid on a custom template (display threshold *P* < 0.001 uncorrected). **(b)** Activation time courses (mean ± s.e.m.) averaged across PU trials in HC and TC. Colored bars are shifted rightward by 4-6 s to account for the delay of the hemodynamic response function Note: rating and wanting onsets are separated by a fixed interval of 6 s; BOLD responses to these phases therefore overlap in this FIR estimate **(c)** Bar graphs (mean ± s.e.m.) and individual data illustrate activation during the wanting phase for both conditions (HC, TC) and item types (PU, UH). Parameter estimates were extracted from peak voxels for illustration only.

### Insulin effects on neural wanting responses

We next examined both main and interaction effects of INI on BOLD activity during food wanting, paralleling our behavioral analyses. For PU items, no session-related differences were observed under NC or HC. However, INI increased activation in the right sFG during the taste context (TC) relative to placebo (peak: 26, 56, 26, P < 0.001 FWE cluster-corrected; Fig. 4). This cluster overlapped with the sFG region recruited by health emphasis under placebo (32 shared voxels under P < 0.001 uncorrected, 13 % of the HC > TC cluster and19 % of the INI > placebo cluster; Fig. 5). The session x condition interaction (TC vs. HC) did not reach significance. Consistent with this, visualized parameter estimates (Fig. 4c) suggest a similar direction of the insulin effect in HC. Moreover, unlike in the placebo session, the HC > TC contrast no longer revealed significant prefrontal activation under insulin. In contrast, INI reduced activation in the left NAc for the TC > NC contrast (peak: -8, 14, -2, *P* = 0.037 FWE corrected), and in the right NAc for TC > HC (peak: 10, 12, -13, P = 0.044 FWE corrected; Fig. 4), consistent with the relative behavioral reduction in PU wanting under the taste focus. Further in line with behavioral findings, no significant INI effects on neural activation were detected for UH items (Supplementary Table 3).

**Figure 4.**
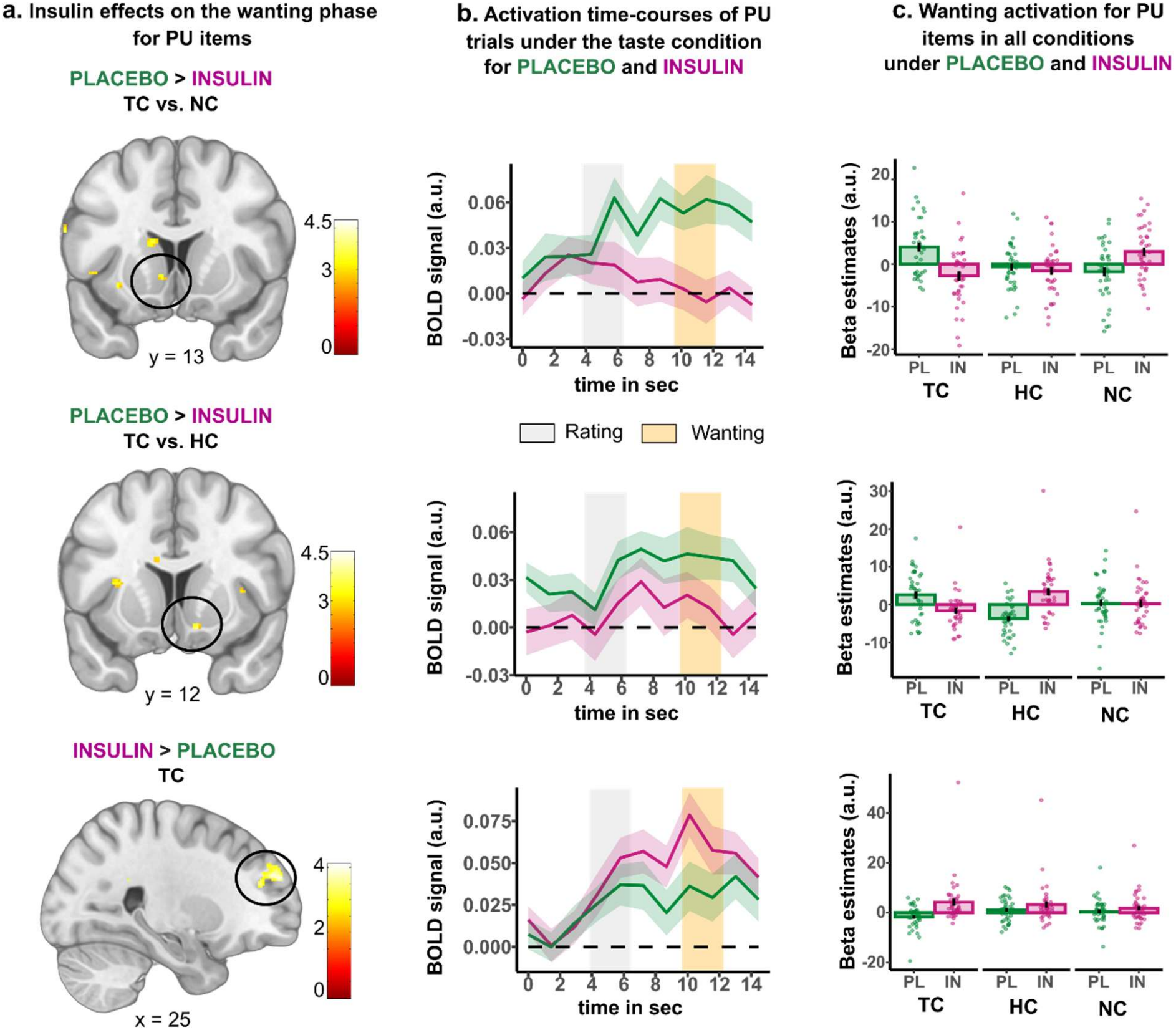
Insulin effects on PU activation patterns. **(a)** General linear modelling of palatable unhealthy (PU) food BOLD signals from the placebo and insulin session revealed decreased activity under insulin in the left nucleus accumbens (NAc) during food wanting for the taste compared to the natural condition, and in the right NAc for the taste compared to the health condition. In contrast, the superior frontal gyrus (sFG) showed greater activity under insulin during PU wanting in the taste condition. All peaks are significant at *P* < 0.05 FWE corrected (NAc: small-volume corrected within the anatomical mask; sFG: whole-brain cluster-level). Activations are overlaid on a custom template (display threshold *P* < 0.001 uncorrected). Black circles highlight the cluster of interest (NAc, top and middle; sFG, bottom). **(b)** Activation time courses (mean ± s.e.m.) averaged across PU trials during the taste condition under placebo and insulin. Colored bars are shifted rightward by 4-6 s to account for the delay of the hemodynamic response Note: rating and wanting onsets are separated by a fixed interval of 6 s; BOLD responses to these phases therefore overlap in this FIR estimate **(c)** Bar graphs (mean ± s.e.m.) illustrate activation during the PU wanting phase for all conditions (TC, HC, NC) and sessions (placebo, insulin); parameter estimates were extracted from peak voxels for illustration only.

**Figure 5.**
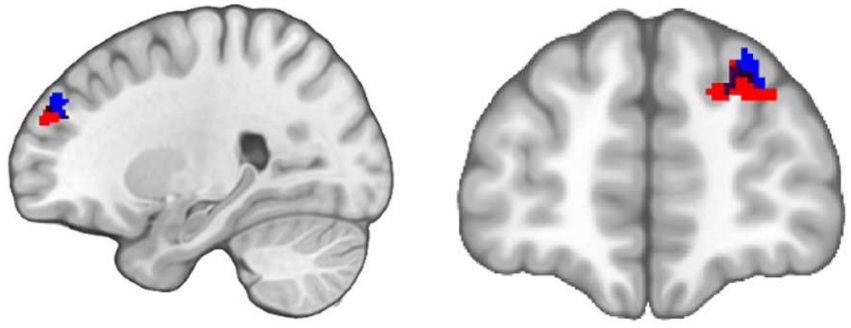
Overlap of prefrontal control and insulin effects. An overlapping cluster in the superior frontal gyrus (sFG) was engaged during wanting decisions for PU items both when health (vs. taste) attributes were emphasized under placebo (blue) and when taste attributes were emphasized under insulin (vs. placebo) (red). Activations are overlaid on a custom template (display threshold *P* < 0.001 uncorrected).

### Temporal dynamics

To further explore condition and insulin effects on temporal dynamics during PU trials, finite impulse response (FIR) modeling of BOLD responses was performed across 14 bins (each 1446 ms), covering the entire trial duration including both rating and wanting phases. The FIR model was used exclusively for visual exploration and was not subjected to statistical analysis. Time courses of peak voxel activity within bilateral NAc and right sFG clusters are shown in Figures 3 and 4. Visual inspection of the FIR data revealed that signal changes in these regions unfolded over the course of the trial, with the most pronounced condition- and insulin-related differences occurring during the food wanting phase.

## Discussion

This study advances our understanding of central insulin action in the regulation of hedonic food wanting in humans by showing that intranasal insulin (INI) dampens motivation to consume highly palatable, unhealthy foods while increasing prefrontal engagement when attention is directed toward taste. These findings extend previous work on insulin effects within mesolimbic pathways to prefrontal processes implicated in dietary regulation, highlighting a metabolic–cognitive interface relevant to hedonic eating.

Consistent with animal and human evidence for inhibitory effects of insulin within dopaminergic regions [7–9], INI suppressed NAc activation during palatability-focused food wanting. The accompanying reduction in grip-force effort accords with the role of accumbens dopamine in appetitive motivation [21–23]. To our knowledge, this is the first study to assess food wanting directly during fMRI following intranasal insulin administration. By measuring the effort participants were willing to exert to obtain food, our task provided a more direct behavioral measure of food wanting than explicit ratings alone [24,25]. Linking this effort to subsequent food receipt and consumption further strengthened its motivational relevance. The behavioral effect on PU wanting was modest (d ≈ 0.35) but similar in magnitude to the INI effect on food valuation previously observed in an independent sample (d = 0.32;[7]).

The attentional manipulation in our design also characterized prefrontal engagement associated with relatively reduced food wanting. Under placebo, emphasizing health rather than taste reduced wanting for highly palatable foods and recruited a lateral superior frontal gyrus (sFG) cluster, a region previously implicated in self-regulation and the goal-directed suppression of hedonic impulses, including in studies using closely related designs [13,15,26,27].

Remarkably, INI increased activity in a partially overlapping prefrontal cluster even in the taste context, showing that insulin-related prefrontal recruitment can under conditions that would normally amplify the hedonic impact on food choice.

This pattern is consistent with models of value-based choice in which decision values are computed as attention-weighted sums of stimulus attributes, such that directing attention toward healthiness rather than tastiness reduces the relative weight of taste in the resulting value signal, and thus wanting [28]. Construal-level theory further holds that immediate, concrete features such as taste are represented at a low construal level, whereas long-term health consequences are represented more abstractly and therefore require greater cognitive effort to prioritize [29]. Within this framework, the relatively reduced wanting and increased prefrontal recruitment under insulin may reflect reduced weighting of immediate hedonic attributes and/or facilitated integration of longer-term considerations into decision-making.

Although the insulin-related increase in sFG activity reached significance in the taste context, the session-by-context interaction was not significant. The prefrontal effect therefore cannot be considered selective to taste-focused wanting. Nevertheless, increased sFG engagement in this context shows that insulin-related prefrontal recruitment can occur without an explicit instruction to consider health attributes. We interpret increased sFG activation as consistent with regulatory processes given this region’s established role in self-regulation over food choice [12,13,15,24]. The convergence of increased sFG engagement with relatively reduced wanting, together with the partial spatial overlap between health-context and insulin effects, supports this interpretation. However, the present design cannot determine whether this engagement reflects changes in attention, attribute weighting, inhibitory control, or other task-related processes, nor does it establish that the prefrontal response mediates the behavioral insulin effect.

How insulin increases prefrontal engagement remains to be determined. Insulin receptors are expressed in the frontal cortex [16–18], and experimental work indicates that insulin shapes glutamatergic and dopaminergic transmission [30] as well as GABAergic tone in prefrontal circuits [31]. Such effects may tune prefrontal responsiveness in a way that supports the flexible encoding of health and taste attributes [13,26], sensitivity to internal metabolic signals [32], and the integration of cognitive (e.g., hippocampus), gustatory (e.g., insula), valence-related (e.g., vmPFC/amygdala [33]), and homeostatic (e.g., hypothalamus) inputs across distributed brain networks [6,34–36]. Central insulin may thus shape the balance between accumbal motivational signals and prefrontal processing during food wanting, consistent with broader models of bottom-up and top-down influences on motivated behavior [12,37,38].

The observed insulin effects on palatable, unhealthy foods fits with findings in rodents showing that, beyond its role in hypothalamic energy homeostasis, central insulin also contributes to non-homeostatic feeding for pleasure [39,40]. In humans, lateral PFC dysfunction has been linked to obesity and unsuccessful dieting [41,42], but these studies were correlational and did not test a causal role of insulin. Our own previous work in older, overweight dieters showed that central insulin sensitivity in mesolimbic pathways predicted and improved with the success of a three-month caloric restriction intervention[11]. Our present findings now provide experimental evidence that central insulin modulates accumbal and prefrontal responses during hedonic food wanting, suggesting that insulin’s contribution to successful dietary choices may also involve prefrontal networks. Whether this holds in clinical samples remains to be tested.

Although obtained in young, healthy participants, our findings may carry translational implications. Brain insulin resistance is increasingly recognized as a contributor to overeating and cognitive decline [43,44]. Impaired insulin signaling may both weaken the suppression of accumbal responses and reduce prefrontal regulatory control, thereby fostering maladaptive food choices. Enhancing central insulin action, either directly through intranasal delivery [45] or indirectly through pharmacological agents such as GLP-1 receptor agonists [46], may therefore be relevant not only for metabolic disorders but also for other conditions characterized by dysregulated motivated behavior, including addiction [47,48]. Insulin’s modulation of prefrontal function may further extend to executive processes such as working memory and impulsivity [36,49].

Several limitations should be acknowledged. We used intranasal insulin administration because it increases central insulin availability within ∼30 min via perivascular/perineural pathways of the olfactory and trigeminal nerves, while largely bypassing the systemic circulation [50]. Peripheral (e.g., subcutaneous or intravenous) administration, in contrast, substantially raises circulating insulin and glucose uptake, carrying a risk of hypoglycaemia and introducing peripheral metabolic effects that are difficult to dissociate from central action [37]. INI is therefore the current standard for isolating central insulin effects in humans, although our findings may not extend to other insulin-enhancing modes of administration [51].

Our sample of healthy, normal-weight individuals limits generalizability to insulin-resistant or obese populations, in whom insulin signaling may be compromised. Further, intranasal insulin effects on food-cue processing have been shown to differ between women and men [52] and across menstrual cycle phases [53]. Although we found no evidence for sex differences, our study was not designed to test sex- or hormone-related effects, and menstrual cycle phase and hormonal status were not assessed. Finally, hedonic eating is multifactorial and influenced by endocrine signals beyond insulin, including ghrelin and leptin [39,54], which should be considered in future work.

Overall, our findings extend central insulin action beyond mesolimbic food valuation to prefrontal responses implicated in dietary regulation. The combination of pharmacological and attentional manipulations links metabolic signaling to appetitive motivation and prefrontal engagement within a single experimental framework. Future studies should determine how these responses relate to one another and whether they are altered in insulin-resistant populations.

## Methods

### Participants

Forty volunteers (20-35 years, M = 25.9, s.e.m. = 0.5, 20 female) participated in the present study, after two individuals had been excluded due to pronounced movement during fMRI data acquisition. Sample size is consistent with the specifications detailed in the approved grant application (DFG BR 2877/6-1) and was considered appropriate based on validation data for fMRI group analyses (N = 40, [55]), assuming medium to large effects sizes with power β of 0.8 and an α of 0.05. Participants were recruited via online announcements and existing databases. As we were interested in participants with normal insulin functioning, which is roughly correlated with body weight, only participants with a BMI of up to 26 kg/m² were recruited. Exclusion criteria were current or past psychiatric or neurological disorders, chronic or acute physical illness including diabetes, current psychopharmacological medication as well as MR-specific exclusion criteria. No participant followed any specific diet at the time of the experiment and over the past 6 months. To exclude systematic confounds, severe food allergies and adherence to a vegan diet were further exclusion criteria. All participants had normal or corrected-to-normal visual acuity. The study was approved by the local ethics committee (Ärztekammer Hamburg, PV 4463), all participants gave written informed consent and were financially compensated for participation.

### Experimental protocol

There were three study days. Following a minimum 10-hour overnight fast (*M* = 11.8, s.e.m. = 0.2), participants arrived for a first study visit. This included blood sampling for metabolic parameters, anthropometric measurements and assessment of demographic characteristics (see Table 1). Individual stimulus sets were created by rating 200 images of food items presented in random order on a computer screen for tastiness and health using 100-step visual analogue scales (from “not at all” to “very much”), along with the questions “Do you know this food?” and “Would you eat this food in the morning?” in a “yes/no” answer format. Responding “no” on either of these two items would exclude it from the task. All colored food pictures were selected from the internet [7,11]and had a white background. Based on these ratings, 40 items were individually selected to fill one of four categories: 15 PU items, 15 UH items, 5 UU items and 5 PH items. PU and UH items were not selected randomly but rank-ordered by the magnitude of the difference between their taste and health ratings (e.g., taste minus health for PU items), with the 15 items showing the largest, most prototypical contrast selected per participant. Items were categorized as tasty/healthy relative to zero on the centered rating scale, except in rare cases with an insufficient number of qualifying items, where each participant’s own median rating was used as an individualized cutoff instead. PH and UU filler items (5 each) were randomly sampled from eligible candidates. Participants also underwent a first training session for the experimental paradigm.

On each of the two scanning sessions, participants arrived in the morning (between 7:30 and 10:30), at the same time of day for both sessions, again after an overnight fast of at least 10h. Following anthropometric measurements, ratings of hunger (“How hungry are you right now?” on a scale from 0 (“not hungry at all”) to 10 (“very hungry”)) and mood (“How is your current mood?” on a scale from 0 (“very bad”) to 10 (“very good”)), and collection of blood samples (Assessment I), participants received 160 IU of insulin (Insuman Rapid, 100 IU ml^-1^, [19]) or vehicle (0.27% m-Kresol, 1.6% glycerol, 98.13% water) by intranasal application. Participants received eight spray puffs per nostril, each puff administering 0.1ml solution containing 10 IU insulin or 0.1ml placebo. Application of insulin and placebo occurred double blind, with randomized and balanced order based on a pre-generated randomization list (assigning half of participants to receive INI at the first session, the other half at the second), held only by the dispensing pharmacy and inaccessible to the experimenters. Before scanning, participants were again familiarized with the task during a training session. Participants started the food wanting paradigm in the scanner 30 min after the nasal spray application to ensure that insulin had time to take effect [50]. After completion of the scan, they again rated their feeling of hunger, and another set of blood samples was collected (Fig. 1, Assessment II). Participants then re-rated the 40 task food items for tastiness and healthiness using the same procedure as on the first day to validate item categorization. The session ended with the serving and consumption of two food items selected from those that had elicited at least 75% of maximum grip force exerted during the task.

### fMRI food wanting paradigm

The task used in this study is a modified version of a food decision paradigm previously established by Hare et al., (2011)[13]. The most important extensions concern the inclusion of explicit taste and health ratings to reinforce contextualization, the use of hand grip force instead of pure ratings as motivational indicator of food wanting, and individualized stimulus sets. During scanning, participants indicated their willingness to eat the presented food in three conditions. In the health condition (HC), they were asked to consider and subjectively decide (yes/no, button press with the left hand) on the healthiness of the food before indicating wanting. In the taste condition (TC), they were asked to consider the tastiness of the food (yes/no) before wanting, and in the natural condition (NC), they were asked to press either of the two buttons before wanting. We opted for a binary (yes/no) taste and health judgment during scanning, rather than the graded VAS ratings used at screening, mainly for logistic reasons: given that our primary outcome of interest was effort-based wanting, we kept the taste and health judgments minimal and technically simple (two-button response box), serving as context cues rather than precise stand-alone ratings. To confirm that this simplified procedure preserved the validity of our hedonic item categorization, participants additionally completed full VAS ratings of tastiness and healthiness for all task items after each scanning session (Supplementary Table 1).

The condition was kept constant for a block of 10 trials, and the beginning of each new block was announced by a specific block cue (see Fig. 1). Participants completed 40 trials (4 blocks) in each condition, with each stimulus presented once per condition; the order of foods and blocks was fully randomized for each participant. Food stimuli (400 x 400 pixels, food on white) were presented centrally on a light grey screen. After half of the 120 trials, there was a 1 min relaxation break followed by a second grip force calibration. Each of the two runs lasted ∼ 16 min (Fig. 1). Stimulus presentation and response recording was controlled in Matlab using the Psychophysics Toolbox extensions.

Participants were instructed to indicate their willingness to eat a mouthful of the presented food by the force they exerted on an fMRI-compatible hand grip device (HHSC-1X1-GRFC-V2, Current Designs). They were informed that their effort would determine the probability of receiving the food afterwards. Before starting the task, a baseline measure of each participant’s maximal effort to squeeze the grip force transducer (defined as the mean of the four highest out of five exertions) was collected. This calibration assessment was repeated after the break to account for fatigue effects. During the food wanting phase, feedback was provided via a thermometer display that filled proportionally to the applied grip force and reached full capacity at 100% of each participant’s maximal force, as determined during calibration and adjusted for each run. A stable level (+/- 300 units) had to be maintained for 1 s before the filling turned from blue to red, signaling the successful registration of the response.

Exerted effort was calculated for each trial *n* in the following way [56]:

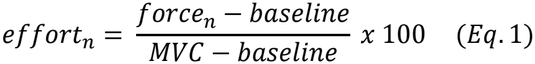

where *force_n_* is the recorded contraction on trial *n*, *baseline* reflects task-independent signal fluctuations assessed before the experiment, and *MVC* denotes the maximal voluntary contraction measured during calibration. Data were log-transformed to meet normality assumptions.

### Statistical analysis

Based on our a priori directional hypotheses (see Introduction), t-tests and directional contrasts were applied one-sided wherever a specific direction of effect was predicted (i.e., reduced PU wanting and accumbal activity under health relative to taste focus, and under INI relative to placebo; increased prefrontal activity under INI during taste focus). All other comparisons were tested two-sided. For repeated-measures ANOVAs involving factors with more than two levels, Greenhouse-Geisser corrections were applied, and corrected degrees of freedom are reported. Significant interactions were followed-up with t-test, which were Holm-Bonferroni corrected for the number of follow-up comparisons per interaction; corrected P-values are reported. Effects sizes for t-tests are reported as Cohen’s d, computed from standard deviation of the paired differences. The significance level was set at α = 0.05.

### MRI data acquisition

Imaging data was acquired on a Siemens PRISMA 3T scanner (Erlangen, Germany), using a 64-channel head coil. fMRI data were obtained using an echo-planar imaging (EPI) sequence with acceleration factor = 2 and multi-band imaging factor = 3, covering 60 slices (voxel size 1.5 x 1.5 x 1.5 mm). Repetition time was 1446 ms, echo time = 30 ms, flip angle = 70°, field of view (FoV) = 225 mm. An additional anatomical image was obtained using a magnetization prepared rapid acquisition gradient echo (MPRAGE) sequence for functional preprocessing (240 slices, voxel size 1 x 1 x 1 mm).

### fMRI preprocessing and analysis

Structural and functional images were analyzed using SPM12 (Welcome Department of Cognitive Neurology, London, UK) and custom scripts in MATLAB. Functional volumes underwent correction for rigid body motion and susceptibility artefacts (realign and unwarp). Structural T1 images were individually co-registered to the mean functional image generated during realignment and then segmented into tissue types that were spatially normalized to MNI (Montreal Neurological Institute). Resulting normalization parameters were then used to transform functional images into MNI space which were then smoothed with a 4-mm full-width at half maximum isotropic Gaussian kernel.

A two-level random effects model, implemented through the GLM in SPM12, was used for statistical analyses. At the single-subject level, onsets of food presentation during the wanting phase were modelled separately for PU, UH and rest (PH+UU) items across each of the three conditions (TC, HC, NC) and convolved with the canonical hemodynamic response function as defined in SPM. Data from the placebo and insulin conditions were specified as separate sessions and entered into one combined model. We applied the GLMdenoise toolbox for MATLAB [57] to enhance the signal-to-noise ratio of the data. GLMdenoise was applied separately within each of the two sessions, yielding session-specific noise regressors, consistent with our previous pharmacological fMRI studies [7,11]. Noise regressors were obtained by performing principal component and cross-validation analyses on voxel time series that, based on an initial first-level model fit, were unrelated to the experimental paradigm. These individual noise regressors were subsequently included as regressors of no interest in the first-level model.

For each subject, contrast images for regressors of interest were then entered into second-level random-effect ANOVA models including the factors item (PU/UH), condition (TC/HC/NC), and session (placebo/insulin). We report results corrected for family-wise error (FWE) due to multiple comparisons. Based on our a priori hypothesis, this correction was applied at the peak level within bilateral anatomical masks of the NAc (Harvard-Oxford atlas 40% threshold, smoothed with 2mm FWHM kernel to account for registration imprecision and partial-volume effects; 681 voxels). Given the considerable variability in prefrontal anatomical localization reported in previous studies on self-control and food processing, we refrained from defining specific prefrontal masks for our a priori hypotheses in these regions. Instead, we applied a whole-brain FWE-corrected cluster threshold of *P* < 0.05 with a cluster-forming threshold of *P* < 0.001 (uncorrected).

## Acknowledgements

We thank L. Tiedemann and C. Büchel for valuable discussions regarding the study design and data analyses, and V. Breckwoldt for her assistance with data collection. We gratefully acknowledge funding from the German Research Foundation (DFG, BR2877/6). The authors report no competing interests.

## Data availability

Behavioral and neural summary data (including demographic and anthropometric data, grip-force wanting data, item-validation ratings, and neural parameter estimates underlying Figs. 2-4 and Supplementary Table 1) are available at https://doi.org/10.6084/m9.figshare.31998999. Unthresholded group-level statistical maps will be made available on NeuroVault upon publication.

## Author contributions

S.B. conceived and designed the study and acquired funding. A.M. conducted the experiments. C.J.G. performed the visualization. C.J.G., A.M. and S.B. analyzed the data and wrote the manuscript.

