## Supplementary information for "Insulin recruits prefrontal processes implicated in dietary regulation"

Supplementary Tables, Results and Methods

**Exploration of sex differences on insulin effect.** We tested whether participants’ sex affected insulin effects on food wanting. Adding sex as between-subject factor to the 3x2 rmANOVA reported in the main text, we found no main effect of sex (*F*_1,38_ = 0.3, *P* = .600) nor significant sex-x-session (*F*_1,38_ = 1.3, *P* = .257), sex-x-condition (*F*_1,38_ = 0.8, *P* = .442) or three-way (*F*_1,38_ = 2.3, *P* = .110) interactions, while the reported session-x-condition interaction remained significant (*F*_2,76_ = 3.3, *P* = .043, $\eta_{p}^{2}$ = 0.08). However, as our study was not designed or powered to detect sex differences, this exploratory subgroup analyses should be interpreted with caution.

In addition, we confirmed that there were no sex differences concerning hunger (*F*_1,38_ = 3.8, *P* = .056, with a trend for higher hunger ratings in male compared to female participants) or mood ratings (*F*_1,38_ = 0.8, *P* = .370).

**Validation of individualized food items sets.** Analyses of ratings of the final, individualized item categories confirmed that participants rated PU items as more tasty (T_39_ = 14.9, *P* < .001, *d* = 2.4) and less healthy (T_39_ = -19.5, *P* < .001, *d* = -3.1, paired t-tests) compared to UH items. To ensure that this effect was still valid at the time of the MRI sessions, participants again rated all 40 items after they left the scanner on both study days (INI and placebo). Repeated measures ANOVA demonstrated that the items still differed on health (*F*_1,39_ = 341.6, *P* < .001, $\eta_{p}^{2}$ = 0.90) and taste(*F*_1,39_ = 108.2, *P* < .001, $\eta_{p}^{2}$ = 0.74), with no main effect for session or item-by-session interaction(all *P* > .25).

|  | **Pre-Rating** | **Post-Rating PL** | **Post-Rating IN** | **PL vs IN** | |
| --- | --- | --- | --- | --- | --- |
|  |  |  |  | **T_(39)_** | ***P*** |
| **health** |  |  |  |  |  |
| all items | -0.07 (0.01) | -0.05 (0.01) | -0.05 (0.01) | 0.68 | 0.50 |
| PU | -0.45 (0.02) | -0.40 (0.02) | -0.40 (0.02) | -0.02 | 0.99 |
| PH | 0.39 (0.02) | 0.40 (0.02) | 0.39 (0.02) | 0.43 | 0.67 |
| UU | -0.36 (0.02) | -0.30 (0.02) | -0.32 (0.02) | 1.09 | 0.28 |
| UH | 0.26 (0.02) | 0.25 (0.04) | 0.25 (0.02) | 0.58 | 0.56 |
| **taste** |  |  |  |  |  |
| all items | 0.14 (0.02) | 0.15 (0.02) | 0.16 (0.02) | -0.96 | 0.33 |
| PU | 0.45 (0.03) | 0.35 (0.03) | 0.37 (0.03) | -1.56 | 0.13 |
| PH | 0.38 (0.02) | 0.38 (0.02) | 0.38 (0.02) | 0.01 | 0.99 |
| UU | -0.12 (0.03) | -0.05 (0.02) | -0.03 (0.04) | -0.76 | 0.45 |
| UH | -0.16 (0.04) | -0.07(0.03) | -0.07 (0.03) | -0.30 | 0.77 |

**Supplementary Table 1. Health and taste ratings.** Pre-ratings were assessed at screening. Post-ratings were assessed at the very end of each scanning session. VAS values were normalized to [-0.67, +0.67] based on the horizontal slider position. Values indicate means with s.e.m. in parentheses. PU: palatable-unhealthy; PH: palatable-healthy; UU: unpalatable-unhealthy; UH: unpalatable-healthy; PL: placebo session; IN: insulin session.

|  | **PL** | | ***P*** | **IN** | | ***P*** | ***P*** |
| --- | --- | --- | --- | --- | --- | --- | --- |
|  | **pre** | **post** |  | **pre** | **post** |  | **(interaction)** |
| Glucose (mmol/l) | 4.8 (0.1) | 4.8 (0.1) | <.05 | 4.7 (0.1) | 4.6 (0.1) | <.05 | n.s. |
| Insulin (pmol/l) | 38.2 (2.8) | 31.2 (2.0) | <.05 | 39.4 (2.8) | 31.8 (1.8) | <.05 | n.s. |
| Hunger (1 - 10) | 5.2 (0.3) | 6.9 (0.4) | <.05 | 5.8 (0.3) | 7.2 (0.3) | <.05 | n.s. |
| Mood (1 - 10) | 7.0 (0.3) | 6.7 (0.2) | <.05 | 6.8 (0.2) | 6.7 (0.2) | <.05 | n.s. |
| Fasting duration (h) | 11.8 (0.2) | |  | 11.8 (0.2) | |  | n.s. |

**Supplementary Table 2. Blood values, hunger, mood and fasting duration at placebo and insulin**. Values indicate means with s.e.m. in parentheses. PL: placebo, IN: insulin.

|  |  | **MNI peak** | | |  |  |
| --- | --- | --- | --- | --- | --- | --- |
| **Brain region** | **Side** | ***x*** | ***y*** | ***z*** | **Cluster size** | **Z** |
| Paradigm induced activation patterns at placebo |  |  |  |  |  |  |
| **PU>UH** |  |  |  |  |  |  |
| Superior frontal gyrus, medial segment | L | -2 | 56 | -2 | 835 | 4.67 |
| Anterior cingulate gyrus | L | -4 | 46 | -7 | Same cluster | 4.33 |
| Precentral gyrus | L | -27 | -8 | 53 | 86 | 4.35 |
| Superior frontal gyrus | R | 26 | -7 | 60 | 195 | 4.46 |
| Middle cingulate gyrus | L | -2 | -14 | 47 | 816 | 4.92 |
| Postcentral gyrus | L | -33 | -26 | 59 | 4052 | 6.65 |
| Precuneus | L | -3 | -54 | 12 | 386 | 5.01 |
|  | R | 3 | -50 | 17 | Same cluster | 4.36 |
| Middle temporal gyrus | R | 51 | -58 | 2 | 85 | 4.18 |
| Cerebellum exterior | R | 21 | -60 | -19 | 1772 | 5.60 |
| Superior parietal lobule | R | 22 | -68 | 53 | 911 | 5.19 |
|  | L | -22 | -74 | 38 | 1380 | 4.71 |
| Occipital pole | R | 14 | -100 | 12 | 3123 | Inf |
|  | L | -12 | -103 | 6 | 1416 | 6.98 |
| **Taste > health condition, PU items** |  |  |  |  |  |  |
| Nucleus accumbens | L | -9 | 16 | -2 | 12 | 3.53* |
| Superior temporal gyrus | L | -60 | -8 | -4 | 108 | 4.92 |
| Supplementary motor cortex |  | 0 | -13 | 52 | 102 | 4.24 |
| **Health > taste condition, PU items** |  |  |  |  |  |  |
| Superior frontal gyrus | R | 22 | 47 | 36 | 251 | 5.12 |
| Neural insulin effects |  |  |  |  |  |  |
| **PL>IN, Taste > natural condition, PU items** |  |  |  |  |  |  |
| Nucleus accumbens | L | -8 | 14 | -2 | 20 | 3.59* |
| **PL>IN, Taste > health condition, PU items** |  |  |  |  |  |  |
| Nucleus accumbens | R | 10 | 12 | -13 | 3 | 3.53* |
| **IN>PL, Taste condition, PU items** |  |  |  |  |  |  |
| Superior frontal gyrus | R | 26 | 56 | 26 | 165 | 4.05 |

**Supplementary Table 3. Peak coordinates and statistics of fMRI analyses.** Montreal Neurological Institute (MNI) coordinates and z values are reported for peak voxels and local maxima within each cluster. All P < 0.05 FWE corrected. Comparable contrasts including UH items revealed no significant activation. L: left, R: right, PL: placebo, IN: insulin, * small volume corrected

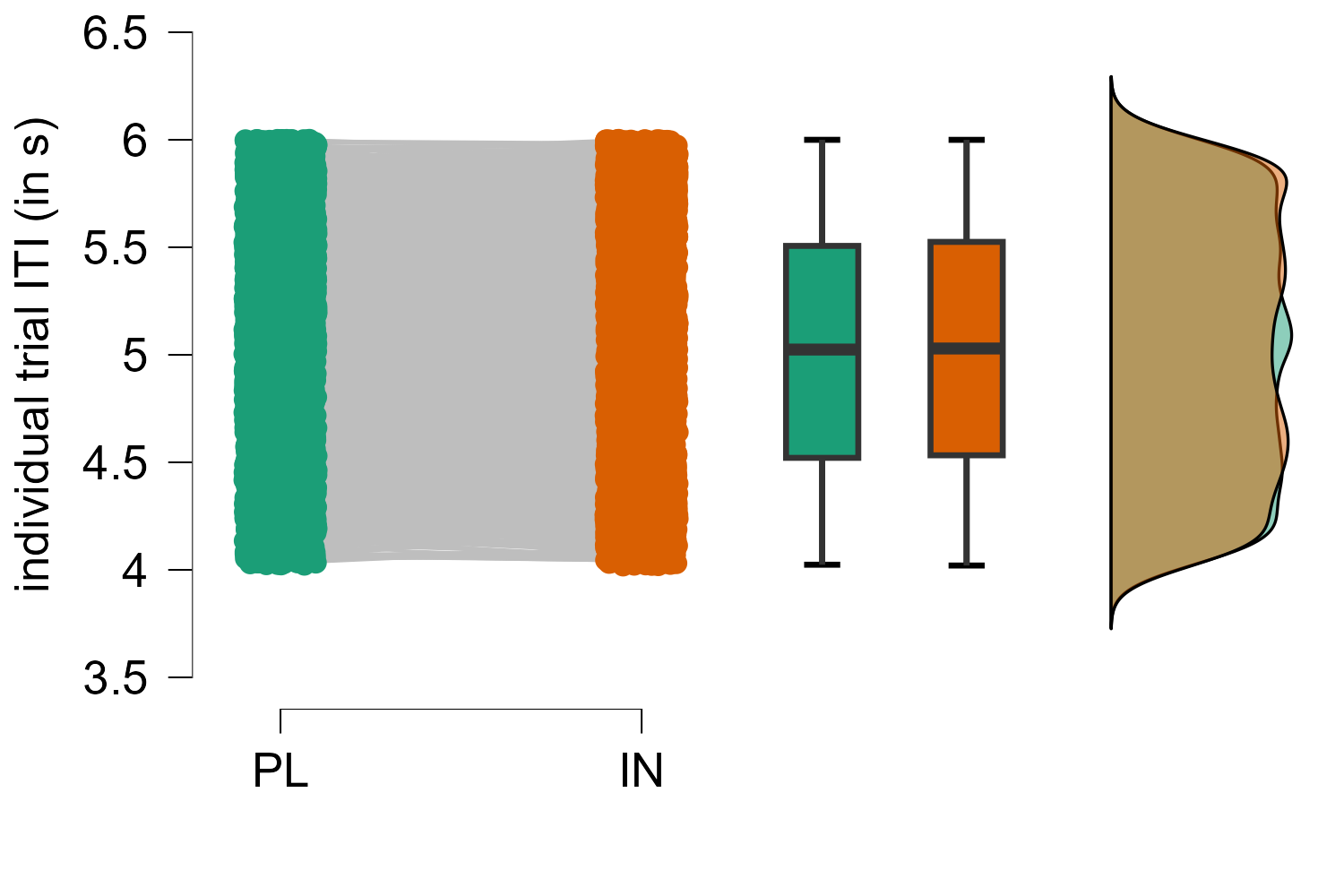

**Supplementary Figure 1. Distribution of ITIs for the placebo and insulin sessions**. The individual ITIs for each participant and each trial were drawn from a uniform distribution with boundaries of 4 and 6 seconds. ITI distributions did not differ between the two sessions: *T*_4058_ = 0.7, *P* = .493; paired t-test.

**Supplementary Methods:**

**Anthropomorphic measures.** Waist and hip circumference, height and weight were measured using normed scales according to standard protocol. Hip circumference was quantified with measuring tape placed at the top of the hip bone (iliac crest) while participants were standing upright. Waist circumference was assessed at the narrowest part of the waist. Body mass index (BMI) was calculated as the weight (kg) divided by the square of the height (meters). Body fat was obtained by bioelectrical impedance analysis using a handheld device.

**Blood samples and analysis.** On the screening day, blood samples were collected using three types of tubes: 7.5 ml serum tubes for insulin, 2.7 ml sodium fluoride tubes for glucose, and 7.5 ml potassium‐EDTA tubes for complete blood count and HbA1c. On each scanning day, prior to insulin/placebo administration, 2.7 ml of blood was drawn into sodium fluoride tubes for glucose analysis and 7.5 ml into serum tubes for insulin; following the MRI scans, additional blood samples for insulin and glucose measurements were collected. All samples were centrifuged for 10 minutes at 3000 × g at room temperature, and the supernatants were stored at −80°C until further processing. Insulin concentrations were determined using an electro‐chemiluminescence immunoassay (Roche, ECLIA), and blood glucose levels were quantified via photometry (Beckman Coulter).
